# In-sensor reservoir computing using genetically modified neuronal cultures for image recognition

**DOI:** 10.64898/2026.12.15.774126

**Authors:** Nobuaki Monma, Hideaki Yamamoto, Yuichi Katori, Shigeo Sato

## Abstract

Optogenetics turns neurons into living photosensors. Because biological neural networks (BNNs) also exhibit high-dimensional dynamics, genetically engineered BNNs could in principle serve as a physical substrate for in-sensor reservoir computing. Here, we tested this idea by developing an all-optical closed-loop system that combines patterned optogenetic stimulation of cultured BNNs, simultaneous calcium imaging, and an output layer trained online by recursive least squares. Using the BNNs as a physical reservoir, we performed binary classification of handwritten digits projected directly onto the networks. Feeding the output-layer signals back into the BNNs every 40 ms improved the separation property without significantly altering short-term memory. Finally, we demonstrated classification of simple image sequences, a task that requires both properties, at more than twice the chance-level accuracy. These results extend the role of BNNs in reservoir computing from processors of encoded signals to substrates that both sense and compute.

## INTRODUCTION

In the von Neumann architecture, data transfer between memory and processor imposes fundamental limits on latency and power consumption, a bottleneck that neuromorphic computing aims to overcome (*1–3*). To this end, the field has drawn on various features of the brain, such as its spike-based computation (*4–7*) and its colocation of memory and processing (*8*). Among neuromorphic frameworks, reservoir computing (RC) exploits the high-dimensional dynamics of a fixed nonlinear system for computation and trains only the linear readout weights. Compared with conventional recurrent neural networks, in which all connection weights must be optimized by gradient-based methods (*9, 10*), this approach substantially reduces the training cost (*11, 12*). Because the reservoir itself need not be trained, any physical system can, in principle, serve as a reservoir provided that it possesses short-term memory (i.e., its current state reflects recent inputs, while the influence of more distant inputs decays) and the separation property (i.e., distinct inputs evoke distinct responses, whereas similar inputs evoke similar ones) (*11–13*). This substrate independence has motivated physical implementations of RC across diverse platforms (*14*), including photonic systems (*15, 16*), memristor arrays (*17*), and spintronic oscillators (*18*).

Regardless of the platform, physical reservoirs typically require their inputs to be encoded as substrate-compatible signals. This encoding step, together with the associated signal conversion and data transfer, requires additional hardware and incurs energy and latency costs (*19, 20*). This limitation has led to the development of a new architecture known as in-sensor RC, in which the sensor itself serves as the reservoir (*19, 21, 22*). By combining sensing and computation in a single substrate, in-sensor RC can remove the need for encoding, analog-to-digital conversion, and data transfer, thus reducing both power consumption and latency. Such in-sensor reservoirs have been demonstrated, for example, in optoelectronic devices for the classification of static images (*20, 23*) and their sequences (*24*). The same approach has also been applied to tactile sensing, with a piezoresistive sensor on a robotic hand used to classify grasped objects (*25*).

Living cells differ from conventional devices and materials in that their sensing functions can be genetically engineered. This capability has been exploited to build cell-based sensors, including bacteria that detect arsenic and mercury (*26*), B cells that identify pathogens via antibodies (*27*), insect cells that respond to odorants via olfactory receptors (*28*), and mammalian cells expressing channelrhodopsin that respond to light (*29*). Among various types of cells, neurons are particularly attractive as in-sensor reservoirs because they interconnect through synapses to form biological neural networks (BNNs) in vitro. The dynamics of BNNs can exhibit both short-term memory and the separation property (*30, 31*). Indeed, previous studies have demonstrated physical RC with cultured BNNs for tasks including speech recognition (*30, 32*), time-series generation (*33*), and static pattern recognition (*34*). In these studies, however, the inputs were first encoded into electrical or optical stimulation patterns. Whether BNNs can act as in-sensor reservoirs, directly receiving spatially structured inputs and mapping them onto linearly separable network states, remains an open question.

Here, we demonstrate that channelrhodopsin-expressing BNNs can act as in-sensor reservoirs that receive raw visual information directly as light, without any input encoding. An all-optical closed-loop system projected the inputs onto the BNNs as patterned light and read out their activity by calcium imaging. The same optics were also configured to deliver feedback from the output layer. We show that handwritten digits projected onto the BNNs are mapped onto population states that a linear readout can classify. We also show that the feedback increased the separability of evoked population dynamics without a detectable change in short-term memory. Finally, we show that the same approach can be further extended to sequence discrimination, a task that additionally demands memory of preceding inputs. These results establish genetically engineered BNNs as a physical substrate in which the sensor and the reservoir coincide.

## RESULTS

### All-optical closed-loop control of BNNs

We developed an all-optical closed-loop system that combines calcium imaging with patterned optogenetic stimulation (Fig. 1A). BNNs were prepared from primary rat cortical neurons, which were transfected with an adeno-associated virus (AAV) vector to co-express the fluorescent calcium indicator GCaMP6s (*35*) and the red-shifted channelrhodopsin ChrimsonR (*36*). In each cycle, a GCaMP6s fluorescence image was transferred from the camera to a computer, where the relative fluorescence change (Δ*F*/*F*) was calculated for each predefined region of interest (ROI). The output signal **y**(*t*) was computed as a weighted sum of these Δ*F*/*F* values, and **y**(*t*) was then linearly mapped to a vector, whose elements set the radius of a circular stimulation pattern and thereby the strength of feedback at that site. The generated pattern was then projected onto the BNNs as feedback via a digital micromirror device (DMD), which patterned light from a 620-nm light-emitting diode (LED) and was synchronized with the camera by a trigger control unit. The entire pipeline was implemented in custom Python code.

**Figure 1:**
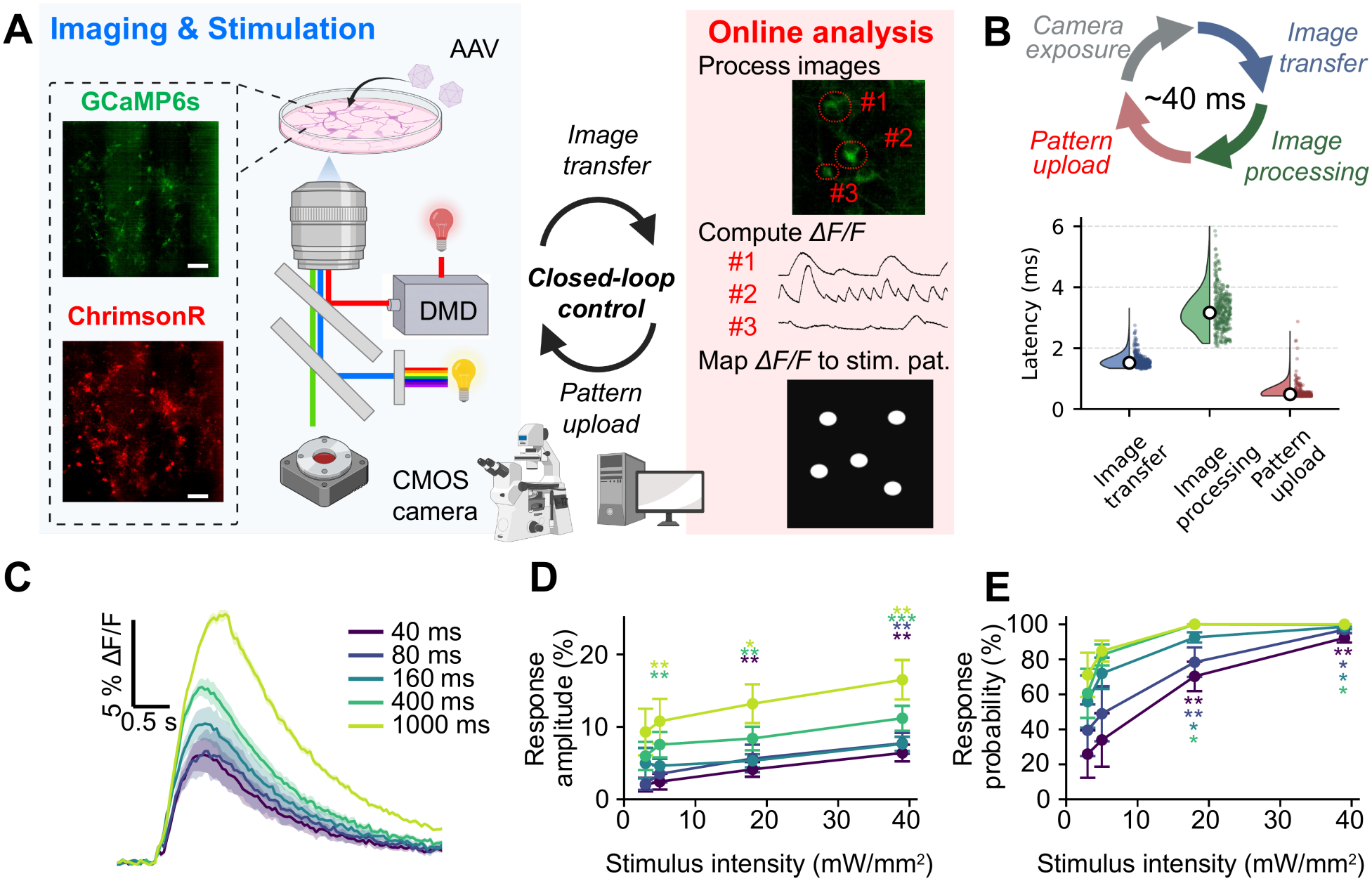
All-optical closed-loop system for real-time readout and stimulation of BNNs. **(A)** Overview of the system. Left, optical path for imaging and patterned stimulation. Insets show fluorescence images of GCaMP6s (green) and ChrimsonR-tdTomato (red) from the same field of view. Scale bars, 100 µm. Right, the online analysis performed on each cycle. **(B)** Top, one closed-loop cycle comprising the 20-ms camera exposure and three subsequent operations. Bottom, latency of image transfer, image processing, and stimulus pattern upload (*n* = 5000 cycles). White dots represent the mean. **(C)** Mean Δ*F*/*F* responses to optical stimulation of different durations (40–1000 ms, color coded) at 18 mW/mm^2^. Shaded areas represent the SD across 10 trials. **(D)** Stimulus-intensity dependence of response amplitude and **(E)** response probability in stimulated neurons. Error bars represent the SEM (*n* = 18 neurons from 6 cultures). Asterisks indicate a significant difference from the lowest intensity. ^***^ *P <* 0.001; ^**^ *P <* 0.01; ^*^ *P <* 0.05 (two-sided paired *t*-test).

We first evaluated the latency of the closed-loop system, whose cycle comprises camera exposure followed by three sequential operations: image transfer, image processing, and stimulus pattern upload (Fig. 1B). Image transfer and pattern upload averaged 1.61 ± 0.66 ms and 0.56 ± 0.89 ms, respectively (mean±SD, *n* = 5000 cycles). Image processing, implemented with vectorized operations, computed Δ*F*/*F* for each ROI and mapped the values to stimulation radii in 3.25 ± 0.70 ms for 32 ROIs (see Methods and Supplementary Fig. S1). The camera exposure time was set to 20 ms. This provided a sufficient signal-to-noise ratio while resolving GCaMP6s fluorescence transients, whose rise and decay times are on the order of tens and hundreds of milliseconds, respectively (*37*). A margin of approximately 15 ms was retained within each cycle that could be allocated to additional processes such as weight updates. The resulting cycle interval of 40 ms reflects a trade-off between the exposure time needed for reliable GCaMP6s signal detection and the cycle speed required for closed-loop feedback.

To characterize the BNNs as photosensors, we next examined how they convert optical input into network activity depending on stimulus intensity and duration. Optogenetic stimulation evoked clear Δ*F*/*F* responses whose amplitude increased with stimulus duration (Fig. 1C). The response amplitude increased with both the intensity and the duration of the stimulation (Fig. 1D). A similar dependence was observed for spot radius, which in closed-loop operation sets the feedback strength by modulating the illuminated area of each neuron (Fig. S2). The response probability also increased with the LED intensity and approached saturation (Fig. 1E). The BNNs thus act as photosensors that nonlinearly transform optical input into network activity, a property suitable for a physical reservoir.

### Spontaneous activity of BNNs

To obtain the high-dimensional dynamics that a physical reservoir requires (*11, 13*), we used micropatterned BNNs, in which restricted connectivity suppresses network-wide bursts and improves reservoir performance (*30, 33*). Primary cortical neurons were cultured in microfluidic devices that comprised 16 wells arranged in a hierarchically modular structure, with four groups in a 2×2 layout, each subdivided into 2 × 2 modules (Fig. 2A). The 100 × 100 µm^2^ wells were interconnected via hairpin-shaped microchannels, giving a path length of 500 µm. This design was intended to restrict excessive synaptic connectivity between modules, while keeping all 16 modules within a single field of view. In each network, 32 neurons were selected as ROIs, two per module in micropatterned networks so that all 16 modules were sampled uniformly, and at random in homogeneous networks.

**Figure 2:**
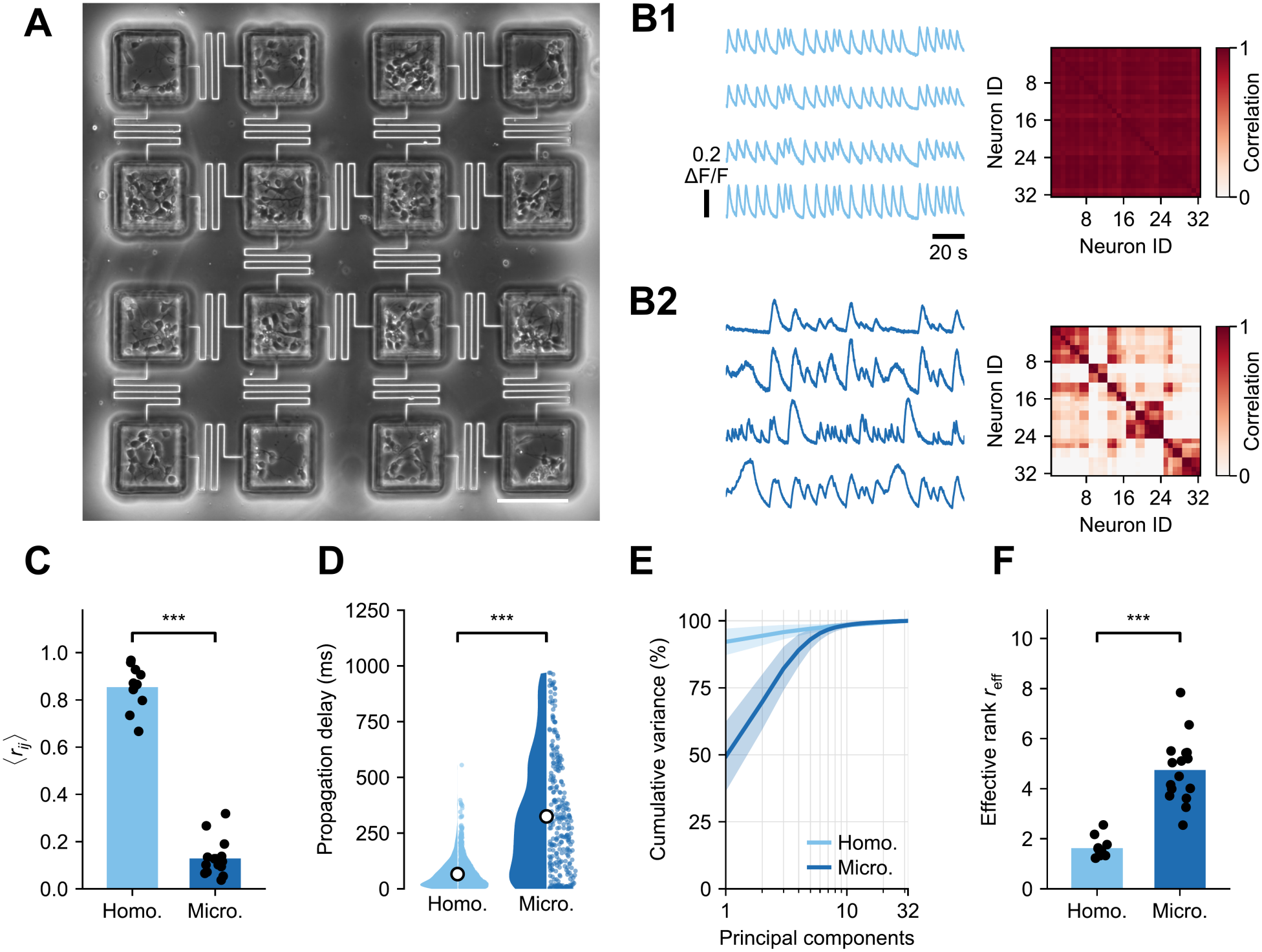
Spontaneous activity of micropatterned and homogeneous BNNs. **(A)** Phase-contrast image of a representative micropatterned BNN. Scale bar, 100 µm. **(B)** Neural activity of homogeneous (B1) and micropatterned (B2) networks. Left, representative Δ*F*/*F* traces. Right, Pearson correlation matrices of the traces. **(C)** Mean pairwise correlation ⟨*r*_*i j*_ ⟩ in homogeneous (Homo.) and micropatterned (Micro.) networks. **(D)** Propagation delay between neuron pairs in directly connected modules (*n* = 1285 pairs in homogeneous and 291 pairs in micropatterned networks). In homogeneous networks, neuron pairs separated by a comparable distance (approximately 200 µm) were analyzed. White dots represent the mean value. **(E)** Cumulative variance explained by PCs. Lines and shaded area indicate mean value and SD, respectively. **(F)** Effective rank. Sample sizes (C, E, F): *n* = 10 in homogeneous and 16 in micropatterned networks. ^***^ *P <* 0.001 (two-sided, unpaired *t*-test).

To test whether this design enriches the network dynamics available for RC, we compared the spontaneous activity of micropatterned networks with that of homogeneous networks at 14–25 days in vitro (DIV) (Fig. 2B). The spontaneous activity of homogeneous networks was dominated by network-wide bursts (Fig. 2B1), whereas that of micropatterned networks was desynchronized, with neurons in different modules firing at different times (Fig. 2B2). Activity in homogeneous networks was highly correlated across nearly all neurons, whereas strong correlations were confined to neurons in the same or neighboring modules, giving the correlation matrix a block structure and a lower mean correlation than in homogeneous networks (*P <* 0.001, two-sided unpaired *t*-test; homogeneous, *n* = 10 networks; micropatterned, *n* = 16 networks; Fig. 2C). Micropatterning also prolonged propagation delays between neuron pairs (*P <* 0.001, two-sided unpaired *t*-test) and broadened their distribution (Fig. 2D).

The dynamics of micropatterned networks were also higher-dimensional. Principal component analysis (PCA) showed that in homogeneous networks the first principal component (PC) alone accounted for 94.6 ± 2.3% of the total variance, whereas in micropatterned networks it accounted for only 49.4 ± 13.0% (Fig. 2E). The effective rank, which quantifies the number of dimensions effectively occupied by the activity (*38*), was significantly higher in micropatterned networks than in homogeneous networks (*P <* 0.001, two-sided unpaired *t*-test; homogeneous, 1.42 ± 0.17, *n* = 10; micropatterned, 4.74 ± 1.31, *n* = 16) (Fig. 2F). Together, these analyses of spontaneous activity suggest that micropatterning yields networks better suited for RC, leading to their use in the remainder of this study.

### Online-timer task and short-term memory

To use BNNs as in-sensor reservoirs, we projected light patterns directly onto the networks and trained a linear readout on the evoked activity (Fig. 3A). We evaluated this system on three tasks. In task (i), an online-timer task requiring short-term memory, the readout was trained to generate a Gaussian pulse at a specific delay after a cue (Fig. 3). In task (ii), a static image recognition task requiring the separation property, the readout was trained to classify images of two handwritten digits (see Fig. 4). Finally, in task (iii), a sequence recognition task requiring both properties, the readout was trained to discriminate sequences of two digits (see Fig. 5). The same training procedure was used for all three tasks. Namely, patterned optical stimulation was delivered to the BNNs every 10 s, and the evoked activity **x**(*t*) was used to train the readout weights **W**_out_ online by the recursive least squares (RLS) algorithm to minimize the error between the output **y**(*t*) = **W**_out_**x**(*t*) and the target signal for each task. The output was also fed back to the BNNs, with the feedback weights **W**_fb_ mapping **y**(*t*) to the radii of circular stimulation spots at designated feedback sites.

**Figure 3:**
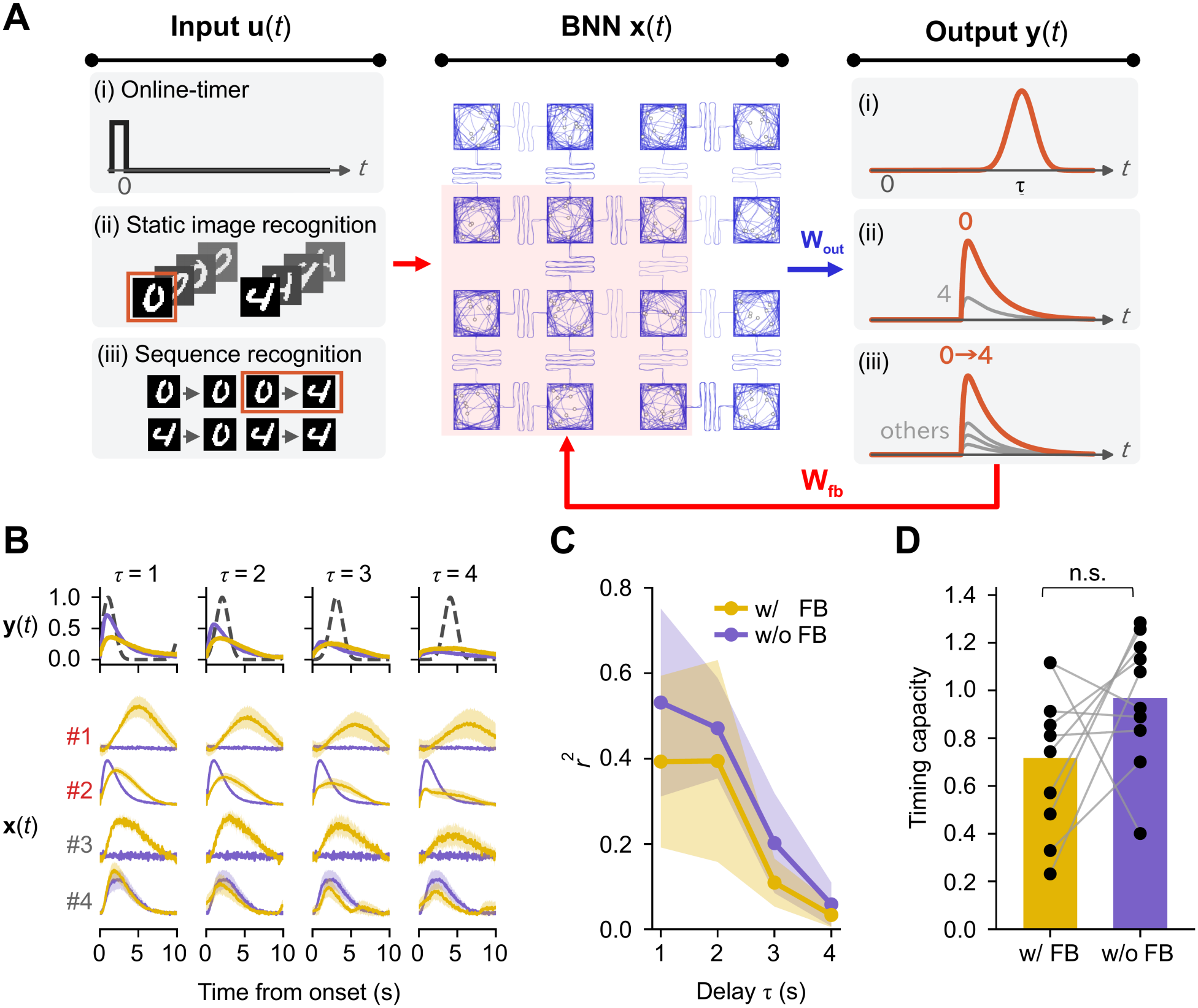
Physical RC using BNNs. **(A)** Overview of the system and the three tasks. **(B)** Online-timer task. Top, trial-averaged output with closed-loop feedback (yellow) and that after switching off the feedback (purple). The target signal is shown in gray. Bottom, corresponding network dynamics. Neurons with a red label received feedback stimulation. Each trace was normalized individually for visibility. Shaded areas represent the SD across 10 trials. **(C)** Coefficient of determination *r*^2^ between output and target for each delay *τ*, evaluated on test trials. Lines and shaded areas indicate the mean and SD (*n* = 10 networks). **(D)** Timing capacity, defined as the area under the *r*^2^(*τ*) curve over *τ* ∈ [1, 4] s. Bars, mean; dots and lines, individual cultures; n.s., not significant (two-sided paired *t*-test).

**Figure 4:**
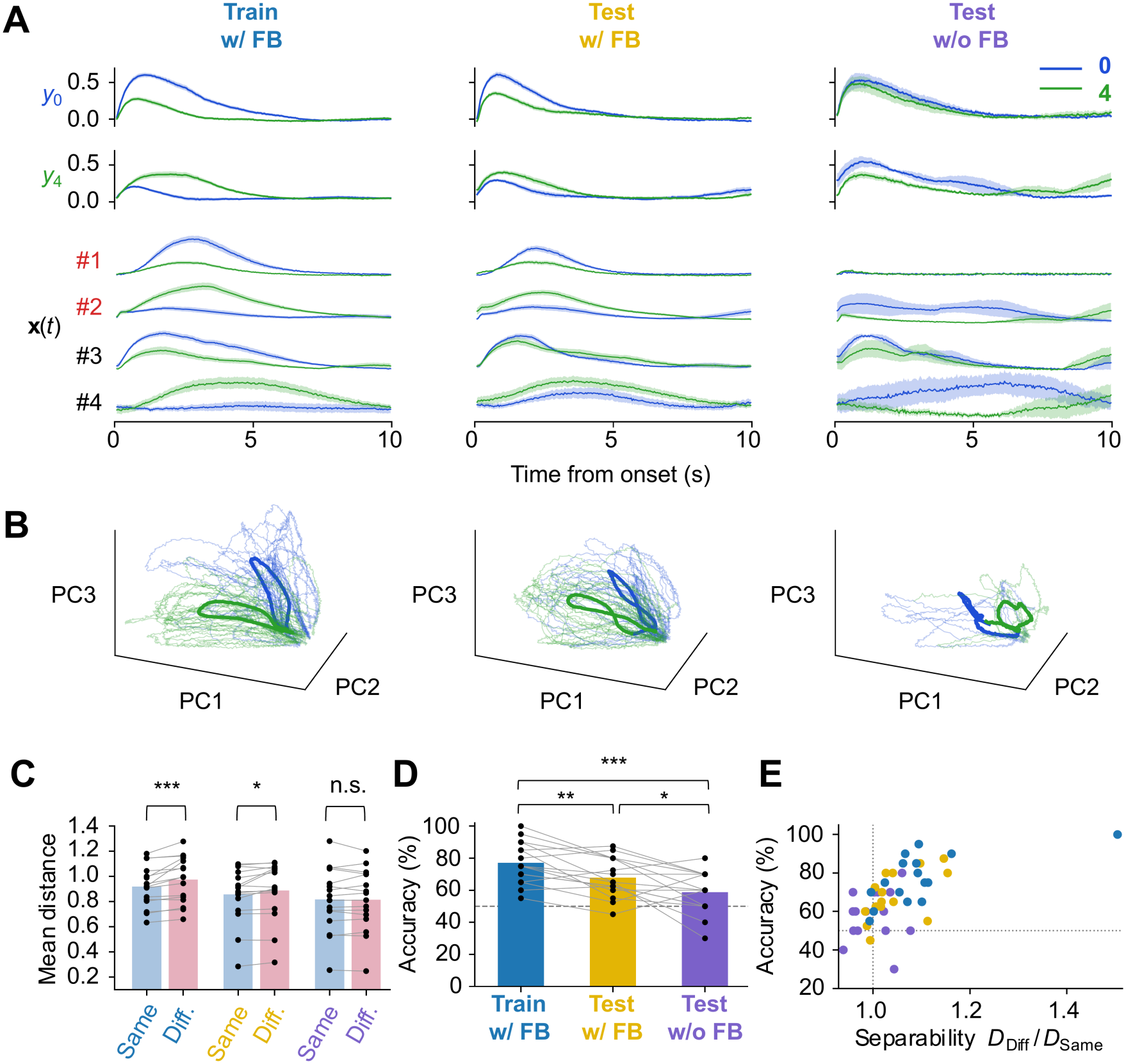
Static image recognition task. **(A)** Representative recording during training with feedback (Train w/ FB), testing with feedback (Test w/ FB), and testing with the loop opened (Test w/o FB). Top, trial-averaged output **y**(*t*) in response to digit inputs of 0 (blue) and 4 (green). Bottom, mean reservoir state **x**(*t*) in response to specific digit inputs. Neurons with red labels received the feedback stimulation from the output layer. Each trace was normalized individually for visibility. Shaded areas represent the SD across 25, 20, and 5 trials per digit for Train w/ FB, Test w/ FB, and Test w/o FB, respectively. **(B)** State trajectories in the space of PCs. Thin and thick lines represent individual and mean trajectories, respectively. **(C)** Mean trajectory distance for same- and different-digit classes. Bars indicate group means, and lines connect data points from the same network. **(D)** Classification accuracy. Dotted line indicates the chance level (= 50%). *n* = 16 networks; ^*^ *P <* 0.05, ^**^ *P <* 0.01, ^***^ *P <* 0.001; n.s., not significant (two-sided, paired *t*-test). **(E)** Accuracy as a function of separability *D*_Diff_/*D*_Same_ colored by condition as in (D).

**Figure 5:**
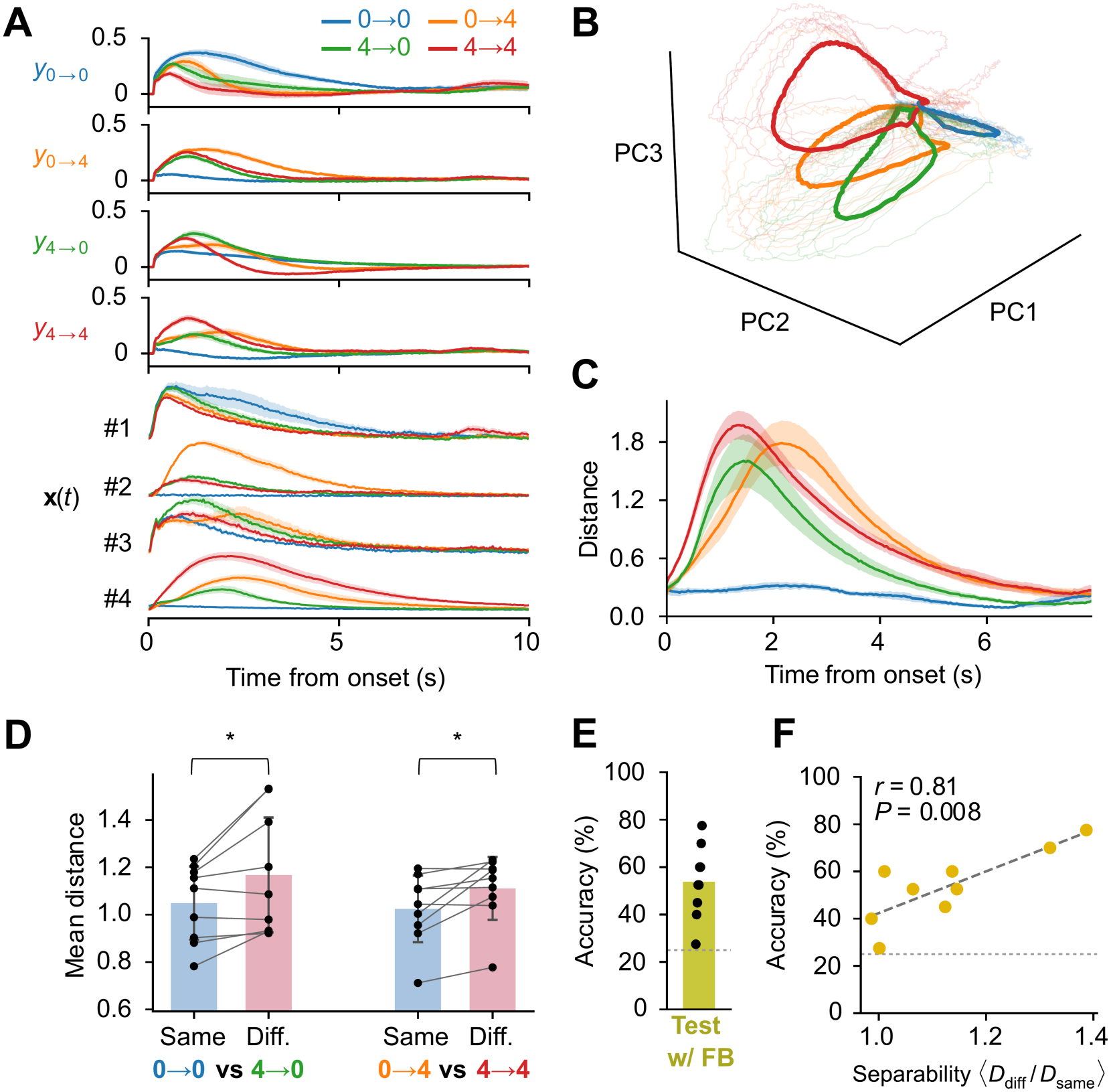
Sequential digit recognition task. **(A)** Trial-averaged network response **x**(*t*) and output **y**(*t*) from a representative sample during the test phase for inputs 0→0 (blue), 0→4 (orange), 4→0 (green), and 4→4 (red). Each trace was normalized individually for visibility. Shaded areas represent the SD across 10 trials. **(B)** Trajectories of BNN dynamics visualized in PC space. Thin and thick lines represent individual and mean trajectories, respectively. **(C)** Time evolution of the trajectory distance between the trial-averaged response to the 0→0 sequence and the single-trial responses to each sequence. **(D)** Mean trajectory distance within a class (Same) and between classes (Diff.) for the pairs of 0→0 vs 4→0 (left), and 0→4 vs 4→4 (right). Lines connect data points from the same culture. **(E)** Test accuracy. Dotted line indicates chance level (25%). **(F)** Accuracy as a function of the mean separability *D*_Diff_/*D*_Same_, with the dashed line showing a linear fit (two-sided Pearson correlation). Sample sizes (D–F): *n* = 9 cultures. ^*^ *P <* 0.05 (two-sided, paired *t*-test).

We first assessed the short-term memory of the BNNs with the online-timer task (*39–42*). In BNNs, information about past inputs is retained in the evoked network dynamics **x**(*t*) on timescales ranging from tens of milliseconds to a few seconds (*30, 31, 43*). This short-term memory allows the reservoir to integrate recent input history, while its finite duration prevents the network state from being influenced by its distant past. Indeed, excessively long memory degrades reservoir performance in both classification (*44*) and time-series generation tasks (*45*). As a computational study suggested that feedback prolongs short-term memory (*42*), we tested this possibility by comparing the length of short-term memory with and without feedback.

Comparison of the task with and without feedback revealed that similar outputs were generated in both conditions. Feedback markedly altered the reservoir dynamics **x**(*t*), evoking larger responses not only in neurons at the feedback sites but also in neurons outside these sites (Fig. 3B). In both conditions, the coefficient of determination *r*^2^ between output and target was highest at a delay *τ* of 1–2 s and decreased to near zero by *τ* = 4 s (Fig. 3C). The timing capacity, defined as the area under the *r*^2^ curve (see Methods), did not differ significantly between conditions (Fig. 3D).

The limited effect of feedback on short-term memory can be understood from the timing of network activity. Because the readout is linear and memoryless, an output that peaks at delay *τ* requires network activity at around that time. Delayed activity could, in principle, arise from two sources, propagation through the network and feedback, but neither provided a sufficient delay in our system. Specifically, because the propagation delay between neurons in directly connected modules was approximately 320 ms (Fig. 2D), even propagation through several microchannels in series would not delay the activity by 3–4 s. Feedback, for its part, acted within a single cycle (40 ms) on the current network state and thus amplified and prolonged ongoing responses rather than delaying their onset (Fig. 3B). As a result, responses were evoked shortly after the input and decayed over a few seconds in both conditions. Taken together, these results indicate that the short-term memory of the BNNs spans a few seconds and is determined mainly by their intrinsic dynamics, which the feedback used here did not extend.

### Static image recognition

Although feedback did not extend short-term memory, it altered the reservoir dynamics (Fig. 3B). We therefore asked whether the feedback affects another fundamental property required for RC, the separation property (*13, 46, 47*). To this end, we trained the system to classify images of the digits 0 and 4 taken from the MNIST dataset (*48*). Each image was projected onto the BNNs for 80 ms.

Because handwriting varies within each class, the task requires the reservoir to map the two classes onto linearly separable states while keeping images of the same class close together in state space. Moreover, we tested the same classification task without feedback to determine its functional role. As shown in Fig. 4A, digit images evoked reproducible responses in BNNs with the closed-loop feedback, and distinct subsets of neurons responded preferentially to one of the two digits during both the training and testing phases (neurons #1 and #3 for digit 0, neurons #2 and #4 for digit 4). At the population level, the trial-averaged trajectories evoked by the two digits, projected onto the first three PCs, formed distinct loops during both training and testing (Fig. 4B). Without feedback, however, this selectivity was not preserved (Fig. 4A). Consistently, the two trajectories overlapped in the PC space (Fig. 4B). Representative single-trial responses **x**(*t*) and the time course and spatial distribution of readout weights **W**_out_ are summarized in Supplementary Figs. S3 and S4.

To quantify these observations, we computed the mean distance between trajectories of the same class (*D*_Same_) and of different classes (*D*_Diff_). With feedback, *D*_Diff_ was significantly larger than *D*_Same_ in both the training and test phases, whereas the two did not differ significantly when the feedback was switched off (Fig. 4C). The classification accuracy followed the same trend (Fig. 4D; training phase with feedback, 77.2 ± 12.9%; test phase with feedback, 67.8 ± 12.2%; *n* = 16 networks from 4 cultures). When the feedback stimulation was switched off, the test accuracy decreased further to 58.6 ± 13.1%, which was above the chance level (two-sided one-sample *t*-test, *P* = 0.017) but significantly lower than the value with the feedback (two-sided paired *t*-test, *P* = 3.3 × 10^−5^). Importantly, the accuracy correlated with the separability of the trajectories, defined as the ratio *D*_Diff_/*D*_Same_. With feedback, the accuracy was correlated with separability (two-sided Pearson correlation test, training, *r* = 0.64, *P* = 0.0075; test, *r* = 0.59, *P* = 0.016), whereas no such correlation was observed without feedback (two-sided Pearson correlation test, *r* = 0.11, *P* = 0.67; Figs. 4E and S5). These results indicate that closed-loop feedback enhances the separation property required for the classification task.

### Sequential digit recognition

Finally, we designed a sequential digit recognition task to test whether BNNs simultaneously utilize short-term memory and the separation property for RC. In this task, sequences of two handwritten digits were projected onto the BNNs, with the first digit replaced by the second after 40 ms, and the linear readout was trained to classify the four possible sequences (0→0, 0→4, 4→0, and 4→4; Fig. 3A). Sequences that share a second digit (0→0 vs 4→0, and 0→4 vs 4→4) can be distinguished only if information about the first digit persists after the second one arrives, which requires short-term memory. The four sequences must also be mapped onto linearly separable states, which requires the separation property.

As in the static image recognition task, the BNNs produced consistent responses to sequential inputs, and individual neurons responded preferentially to particular sequences (Fig. 5A; neuron #1 for 0→0, neuron #2 for 0→4). Consistent with this selectivity, the population activity evoked by each sequence followed a distinct trajectory in the PC subspace (Fig. 5B), suggesting that the BNNs mapped different input sequences onto separable states. Single-trial responses are shown in Fig. S6, and the time evolution and spatial distribution of the readout weights **W**_out_ are summarized in Fig. S7.

Trajectories diverged more slowly when the sequences shared their first digit (Fig. 5C). To quantify this divergence, we computed the distance *d*_*kl*_ (*t*) between the trial-averaged response to the 0→0 sequence and the single-trial responses to each of the four sequences. Analyses revealed that the responses to the 4→0 and 4→4 sequences diverged from the 0→0 response immediately after stimulus onset. In contrast, the response to the 0→4 sequence diverged more slowly, and its distance from the 0→0 response peaked later, as expected if the early response is governed by the shared first digit. This time course suggests that the BNNs retained information about the first digit while responding differently to different input sequences, consistent with both short-term memory and the separation property. Quantitatively, the mean value of the different-class distance *D*_Diff_ was significantly larger than the same-class distance *D*_Same_ even for class pairs sharing a second digit (Fig. 5D).

Consistent with this separation, classification accuracy averaged 53.9% across networks, significantly above the chance level of 25% (*n* = 9; Fig. 5E; two-sided one-sample *t*-test, *P* = 4.7 × 10^−4^). The accuracy nevertheless varied widely across networks, ranging from 27.5% to 77.5%. To identify the mechanisms underlying this variation, we quantified the separability of each network as the ratio *D*_Diff_/*D*_Same_. Classification accuracy was strongly correlated with the separability (two-sided Pearson correlation test, *r* = 0.81, *P* = 0.0078; Fig. 5F), suggesting that the performance of each network reflected how well it separated the input sequences. Taken together, these results indicate that BNNs under closed-loop feedback, which exhibit both short-term memory and the separation property, can serve as in-sensor reservoirs for temporal sequences of images.

## DISCUSSION

We have shown that BNNs genetically engineered to respond to light can act as in-sensor reservoirs. These networks received spatially structured light patterns directly and classified both static images and temporal sequences of images. We further found that closed-loop feedback of the output signal to the BNNs enhanced the separation property of the BNNs, without extending their short-term memory. These results were obtained with an all-optical closed-loop system, which provides a simple yet flexible platform for in-sensor BNN RC. The feedback loop, which operates on a 40-ms cycle, could allow the system to be extended to applications such as locomotion control (*49*) and sensorimotor control (*50,51*). Moreover, our approach is not restricted to two-dimensional neuronal cultures, and could be applied to brain organoids (*32, 52, 53*).

Our in-sensor RC system could be extended to other input modalities simply by changing the sensory protein expressed in the BNN (*54*). Mechanosensitive channels such as MscL can render BNNs sensitive to ultrasound (*55*), and chemogenetic receptors such as PSAM-PSEM systems can render them sensitive to synthetic ligands (*56, 57*). Extending this principle to receptors with native chemical specificity, such as olfactory receptors (*28*), may yield biosensors for chemical species that are difficult to detect with conventional solid-state sensors. This reconfigurability clearly distinguishes the present system from physical reservoirs built from solid-state devices and materials.

Unlike in numerical models (*42*), output feedback did not measurably extend the short-term memory of the BNNs. Two factors may account for this difference. First, feedback was delivered without an added delay and only to a subset of the network, whereas feedback in numerical implementations is typically provided to every unit of the reservoir (*42, 58, 59*). Such immediate and spatially restricted feedback is unlikely to generate the delayed activity needed to prolong the network response. Second, the synchronized bursts that remain in the present networks may reset the network state, so that the history of past inputs is lost within a few seconds. By contrast, closed-loop feedback sustained periodic waveforms lasting tens of seconds in a 128-module BNN (*33*), which suggests that the timescale supported by feedback depends on the network structure and on the feedback configuration. For the present tasks, a memory of a few seconds was favorable, as the response to each input decayed within the 10-s interval between successive inputs. For tasks that require longer short-term memory, the necessary delays could be provided, for example, by ring-shaped connectivity (*60*), which exploits propagation delays, or by delays introduced into the feedback pathway.

The all-optical closed-loop system has two limitations. First, its temporal resolution is limited by the exposure time required for calcium imaging, a constraint that cannot be resolved by accelerating other processes of the loop. A shorter exposure lowers the signal-to-noise ratio of the recorded calcium transients, and compensating with stronger excitation light increases the risk of phototoxicity, which is unacceptable in prolonged experiments. Second, spatial and temporal resolution trade off against each other. Pixel binning accelerates the online closed-loop operations but reduces the spatial resolution of the acquired images. Indeed, image acquisition, stimulus delivery, and activity readout were all prolonged without binning, and the per-frame latency exceeded the time available for real-time computation even for a single ROI (Fig. S8). Although these limitations are critical for closed-loop operation, they can be addressed by technical improvements, such as more sensitive and faster calcium indicators (*37*) and processing on field-programmable gate arrays (*61, 62*). Alternatively, optical stimulation could be combined with high-density microelectrode array (MEA) recording to exploit the high temporal resolution of MEAs (*63*). These approaches would address the two limitations and make the system a more versatile platform for BNN-based physical RC.

## MATERIALS AND METHODS

### Microfluidic devices

Microfluidic devices were fabricated using polydimethylsiloxane (PDMS) via the replica molding method (*64–66*). Briefly, a negative master mold was first fabricated by patterning two layers of photoresist, SU-8 3005 and SU-8 3050, on a 2-inch silicon wafer. The three-dimensional structures of the master mold were evaluated using confocal microscopy (VK-X260, Keyence). Subsequently, PDMS gel (Sylgard 184, base and curing agent mixed at 7.5:1 (w/w)) was poured onto the master mold, cured in an oven for 3 h at 60 ^°^C, and then peeled off from the mold with tweezers. Prior to cell culture, the microfluidic film was sterilized by UV irradiation. The hairpin-shaped microchannels were 3.41 ± 0.12 µm wide and 3.18±0.07 µm high (mean±SD; *n* = 5 channels).

### Cell culture

The microfluidic device attached to a coverslip coated with poly-D-lysine was first immersed in a neuronal plating medium [Minimum Essential Medium (MEM) (11095-080, Gibco) + 5% fetal bovine serum + 0.6% D-glucose] and stored overnight in an incubator. Rat cortical neurons were obtained from E18 embryos. Briefly, the dissociated cells were suspended in plating medium at a density of 5.3-7.1 × 10^4^ cells/cm^2^. The coverslip with the microfluidic device was then transferred and placed upside down in a cell culture dish with glial cells grown in N2 medium [MEM + N2 supplement (*67*) + 0.5 mg/mL ovalbumin + 10 mM HEPES]. At 4 DIV, half of the medium was removed from the petri dish, AAV was added at the concentration of 1 µl/mL for GCaMP6s (Addgene viral prep #100843-AAV1; *>*1.2 × 10^10^ vg/mL) and 0.8 µl/mL for ChrimsonR (Addgene viral prep #59171-AAV1; *>*1.0×10^10^ vg/mL). At 5 DIV, cytosine arabinoside (1 µM) was added to prevent glial cell proliferation and the previously removed medium was reintroduced. Each BNN contained 141 ± 60 cells, as counted from phase-contrast images acquired at 1–2 DIV (*n* = 16 networks from 4 independent cultures). All animal experiments and those involving viral vectors were approved by the Tohoku University Center for Laboratory Animal and Gene Researches (approval numbers: 2020AmA-001, 2026AmA-001, 2021EeLMO-001).

### Calcium imaging

For the recording, the cells were transferred to a HEPES-buffered saline solution (128 mM NaCl, 4 mM KCl, 1 mM CaCl_2_, 1 mM MgCl_2_, 10 mM D-glucose, 10 mM HEPES, and 45 mM sucrose), and fluorescence calcium imaging was performed using an inverted microscope (IX83, Olympus) equipped with a 20× objective lens (numerical aperture, 0.70), a white-light LED (Solis-3C, Thorlabs), a mirror unit (U-FBNA, Olympus), a scientific CMOS camera (ORCA-Fusion BT, Hamamatsu Photonics), and a stage-top incubator (37 ^°^C). Three or four networks were selected from a single coverslip, and spontaneous activity was recorded for 5 min at 25 frames per second before the RC tasks.

Neural activity was extracted as the relative fluorescence intensity, Δ*F*/*F* = (*F* (*t*) − *F*_0_)/*F*_0_, computed for each ROI from the acquired fluorescence images, where *F* (*t*) and *F*_0_ are the instantaneous and baseline fluorescence intensities, respectively. First, the ROIs were defined using a graphical user interface (GUI) implemented in custom Python scripts. We selected 32 ROIs per network, randomly for homogeneous networks and two per module for micropatterned ones. Second, the mean fluorescence intensity *F* was extracted from ROIs. Finally, Δ*F*/*F* was calculated using a time-dependent baseline *F*_0_ that was determined as the median value over a 10-s recording and then kept constant to reduce the computational cost during closed-loop operation. Note that the process of extracting the mean value of fluorescence intensity *F* was accelerated by a vectorized implementation (see Fig. S1 for details).

### Optogenetic stimulation

Stimulation of cultured neuronal networks was performed by activating ChrimsonR with patterned light. The patterned light was generated using a DMD (Polygon1000-G, Mightex) coupled to a red LED (Solis-620D, Thorlabs) and delivered to BNNs by reflecting the light with a short-pass dichroic mirror (FF556-SDi01, Semrock). The stimulation intensity was calculated by dividing the optical power, measured with a thermal power sensor (S175C, Thorlabs), by the illuminated area. The stimulus intensity was set to 18 mW/mm^2^, unless otherwise noted. The stimulation sites for feedback and the regions for the cue and digit inputs were defined manually using a custom GUI.

To analyze the dependence of evoked responses on light intensity and stimulus duration, stimuli were applied at four light intensities (3, 5, 18, and 39 mW/mm^2^) and five durations (40, 80, 160, 400, and 1000 ms), with 10 trials per condition. A neuron was considered to respond on a trial if its peak Δ*F*/*F* within 3.0 s after stimulus onset exceeded 4.417 times the SD of its pre-stimulus baseline. The response probability for each condition was defined as the fraction of trials in which response crossed the threshold.

### Activity analysis

To quantify the synchrony between neurons *i* and *j*, we computed the Pearson correlation coefficient *r*_*i j*_ as

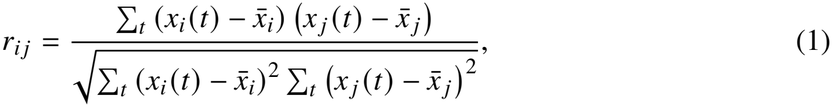

where *x*_*i*_ (*t*) is the relative fluorescence intensity Δ*F*/*F* of neuron *i* and 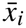 is its temporal means.

The propagation delay between neurons *i* and *j* was calculated from the cross-correlation function *R*_*i j*_ (*τ*), given by

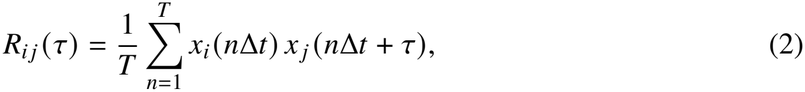

where *T* is the total number of time steps, Δ*t* (= 40 ms) is the update interval, and *τ* is the time lag (−1 ≤ *τ* ≤ 1 s). The propagation delay was defined as the absolute value of the lag at which *R*_*i j*_ (*τ*) was maximal, and the delays of neuron pairs in directly connected modules were calculated for each network and pooled across networks. Neurons with no onset were excluded from this analysis.

PCA was used to characterize the network dynamics in a reduced-dimensional space by identifying orthonormal vectors **v**_*k*_ ∈ ℝ^*N*^ (*k* = 1, …, *N*) that capture the directions of maximal variance in the population activity. First, the matrix of relative fluorescence intensities **X** = [**x**(1), …, **x**(*T* Δ*t*)]^⊤^ ∈ ℝ^*T*×*N*^ was centered by subtracting the temporal mean of each neuron. Projecting the centered data 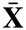 onto a unit vector **v** gives the time series 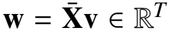, which has zero mean and variance

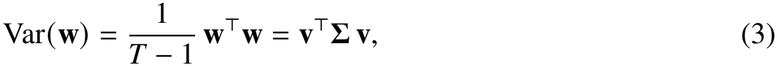

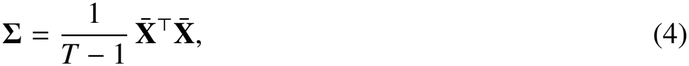

where Σ ∈ ℝ^*N*×*N*^ is the covariance matrix of population activity. Maximizing Var(**w**) by the Lagrange multiplier method leads to the eigenvalue equation Σ**v** = *λ***v**. The PCs **v**_*k*_ were accordingly obtained from the eigendecomposition of the covariance matrix,

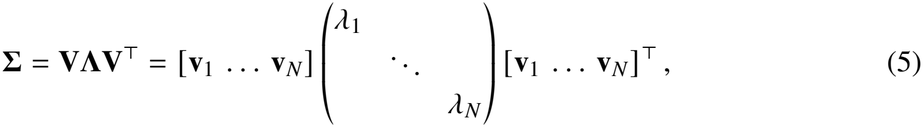

where **Λ** ∈ ℝ^*N*×*N*^ is the diagonal matrix of the eigenvalues *λ*_1_ ≥ · · · ≥ *λ*_*N*_ ≥ 0, and *λ*_*k*_ is the variance of the activity projected onto **v**_*k*_. The fraction of variance explained by the *k*-th PC is the normalized eigenvalue *p*_*k*_ = *λ*_*k*_/tr(**Λ**), and the cumulative variance explained by the *m* largest PCs is given by 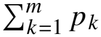. For Fig. 4B, the PCs were derived from the average of the covariance matrices of the three phases to avoid bias toward the phase with feedback.

The effective dimensionality of the network activity was quantified by the effective rank (*38*),

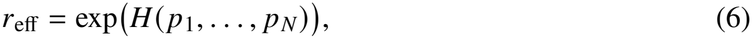

where *H* is the Shannon entropy of the normalized eigenvalues *p*_*k*_,

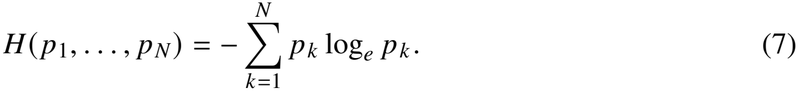

An effective rank close to one indicates that the entire population behaves as a single unit, and the responses to different inputs can differ only in amplitude, not in direction. In contrast, a larger value indicates that the variance is distributed across multiple PCs, which, in principle, allows the network to represent different inputs as separable patterns.

### Recursive least-squares algorithm

The readout weights **W**_out_ were updated by the RLS algorithm (*68*) to minimize the difference between the output signal **y**(*t*) = **W**_out_**x**(*t*) and the target signal **d**(*t*), as

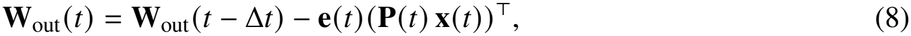

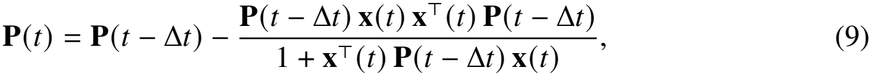

where **e**(*t*) = **y**(*t*) − **d**(*t*) is the output error, **P**(*t*) ∈ ℝ^*N*×*N*^ is the inverse correlation matrix of **x**(*t*), and Δ*t* (= 40 ms) is the update interval. The matrix **P** was initialized as **P**(0) = **I**/*α*, where **I** is the identity matrix and *α* (= 10) is a regularization parameter.

### Reservoir computing

In all tasks, an optical stimulus **u**(*t*) was projected onto the BNN every 10 s, the evoked activity was taken as the reservoir state **x**(*t*) = Δ*F*/*F* (*t*), and the output was obtained as **y**(*t*) = **W**_out_**x**(*t*). In the condition with feedback, the signal **f** (*t*) = **W**_fb_**y**(*t*), where **W**_fb_ is a uniform random matrix with a connection probability of 50%, was delivered to the BNN as circular stimulation spots. The radius of the *i*-th spot was *r*_*i*_ (*t*) = *A*_max_ tanh (| *f*_*i*_ (*t*) |), where *f*_*i*_ (*t*) is the *i*-th element of **f** (*t*) and *A*_max_ (=5 px) is the maximum radius. In the condition without feedback, feedback stimulation was switched off after training with feedback, and the output was computed with same readout weight **W**_out_.

In the online-timer task, the readout was trained to generate an output signal at a delay *τ* after a cue. Three neighboring modules were selected in each network, and on every trial the same three modules were illuminated in full with square light patterns for 80 ms. The target **d**(*t*) was a Gaussian (*σ* = 0.8 s) peaking at a delay *τ* (1–4 s) after the stimulus, and *τ* was varied over the same range in both conditions. Performance was quantified as the coefficient of determination *r*^2^ between the output **y**(*t*) and the target **d**(*t*) during test trials, and the timing capacity was defined as the area under the *r*^2^(*τ*) curve over *τ* ∈ [1, 4] s.

For the static image recognition task, images of the digits 0 and 4 were extracted from the MNIST dataset (28 × 28 pixels/image, *n* = 50 images per digit), loaded onto the DMD, and projected onto the BNN for 80 ms. Each image was enlarged threefold and projected only once per session. To avoid projecting the image onto regions lacking cell bodies, each image was divided into a 3 × 3 grid, and each segment was projected onto one of the 3 × 3 wells in one corner of the network. The predicted class was defined as the class corresponding to the output unit with the largest summed value during the Δ*T* = 2480-ms following the 80-ms stimulus, given by 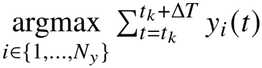, where *t*_*k*_ is the onset of the *k*-th input, and *N*_*y*_ is the number of output units. Accuracy was evaluated as the fraction of correct predictions. We used 50 training and 40 test samples with feedback, followed by 10 test samples without feedback on the same network. The number of samples in the last phase (test without feedback) was restricted to 10 to avoid phototoxicity and photobleaching. The sequential digit recognition task followed the same procedure, except that the input was switched from the first digit to the second after 40 ms and that 40 samples each were used for training and testing with feedback.

#### Trajectory analysis

The distance between trajectories was calculated to quantify the similarity of network dynamics between trials. For this, the activity of each ROI was normalized over all time points and all ROIs. The recording was then divided into trials, and the trajectory in the *k*-th trial is denoted by **x**_*k*_ (*t*) ∈ ℝ^*N*^, where *N* is the number of nodes. For trials *k* and *l*, the normalized distance was defined as

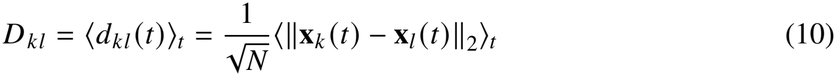

where ∥ · ∥_2_ is the L2 norm, and ⟨·⟩_*t*_ denotes the temporal average. The temporal average was computed over the 2480-ms period following the 80 ms digit input. The mean distances between trajectories evoked by inputs of the same class and of different classes were defined as *D*_Same_ and *D*_Diff_, respectively,

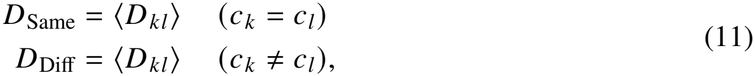

where *c*_*k*_ is the class of the input in the *k*-th trial and ⟨·⟩ denotes the mean over the corresponding trial pairs.

## Acknowledgments

We thank Mr. Iori Morita and Ms. Kazue Arai at the Research Institute of Electrical Communication (RIEC), Tohoku University for the fabrication of the photomasks and for the assistance in cell culture.

## Author contributions

Conceptualization: N.M. and H.Y. Methodology: N.M. Software: N.M. Investigation: N.M. Formal analysis: N.M. Data curation: N.M. Visualization: N.M. Supervision: H.Y., Y.K., and S.S. Project administration: H.Y. Funding acquisition: H.Y., Y.K., and S.S. Writing—original draft: N.M. and H.Y. Writing—review and editing: Y.K. and S.S.

## Data and materials availability

All data and codes that support the findings of this study are available from the corresponding author upon reasonable request.

## Supplementary materials

Materials and Methods

Figs. S1 to S8

## Supplementary Materials for

### Materials and Methods

#### Acceleration of activity extraction

To reduce the time required to extract the neuronal activity **F** ∈ ℝ^*N*^ from acquired images, the computation in the closed-loop operation was vectorized. When the mean fluorescence is computed sequentially for each ROI, computation time grows with the number of ROIs. Here, in the vectorized implementation, all ROIs were represented by a single normalized weight matrix **A** ∈ ℝ^*N*×*HW*^, where *H* and *W* are image height and width in pixels, respectively. The element *A*_*nm*_ equals 1/*s*_*n*_ if the *m*-th pixel belongs to the *n*-th ROI and 0 otherwise, where *s*_*n*_ is the number of pixels in the *n*-th ROI. The mean fluorescence of all ROIs **F** was then obtained with a single matrix-vector product

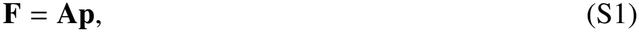

where **p** ∈ ℝ^*HW*^ is the flattened fluorescence image at time *t*. As shown in Fig. S1A, vectorization reduced the computation time for 32 ROIs from 10.41 ± 1.90 ms to 3.25 ± 0.70 ms (*n* = 5000 trials) and weakened its dependence on the number of ROIs (Fig. S1B). For 200 ROIs, for example, the computation time decreased from 51.7 ms to 15.3 ms, corresponding to a 3.4-fold reduction.

### Supplementary Figures

**Figure S1:**
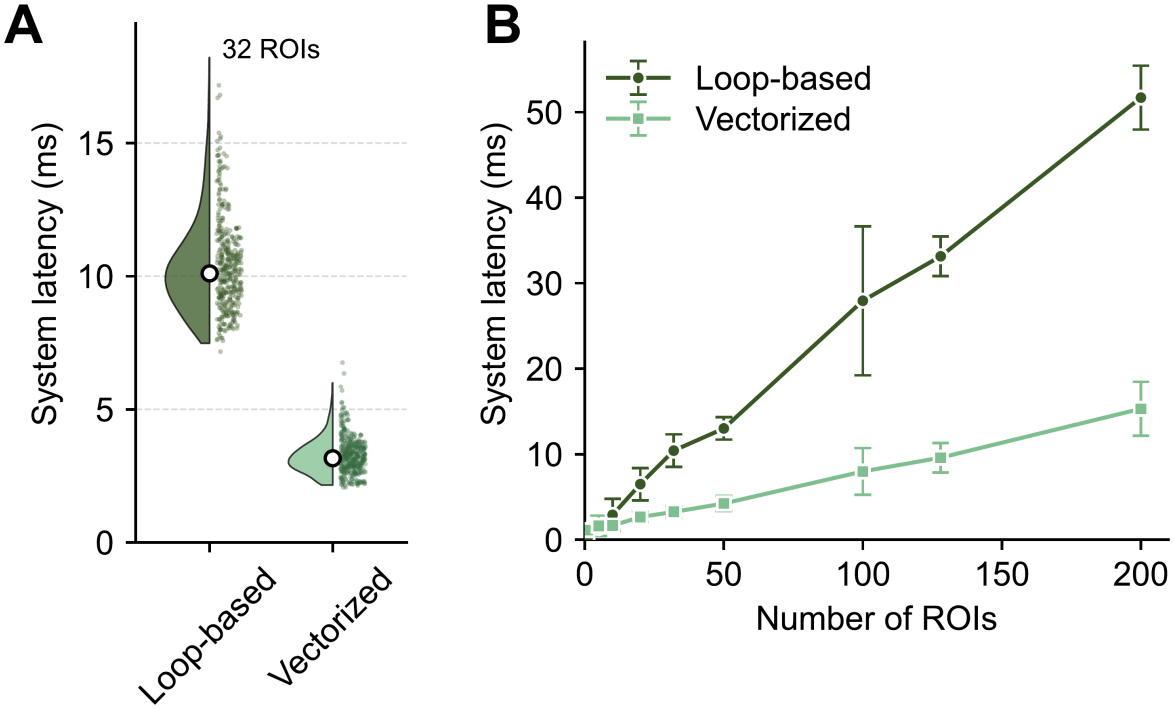
Acceleration of activity extraction by vectorization. **(A)** Latency of signal extraction with the loop-based (dark-green) and vectorized (green) implementations, for 32 ROIs (ROI radius, 5 px; *n* = 5000 trials per condition). Error bars denote SD. **(B)** The dependence of computation time on the number of ROIs.

**Figure S2:**
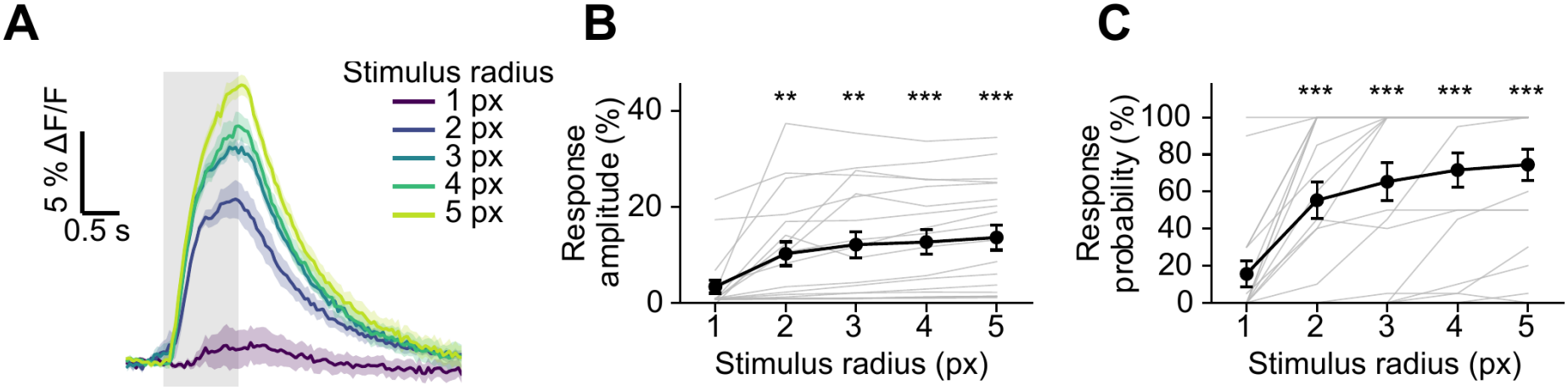
Dependence of evoked responses on stimulus radius. **(A)** Mean Δ*F*/*F* responses of a representative neuron to optical stimulation of different radii (1–5 px) at stimulus intensity of 18 mW/mm^2^. The gray band indicates the stimulation period (1 s). Shaded areas represent the SEM across 10 trials. **(B)** Stimulus-radius dependence of response amplitude and **(C)** response probability in stimulated modules. Gray lines represent individual modules. Error bars represent the SEM (*n* = 19 modules from 4 cultures). Asterisks indicate a significant difference from the smallest radius (1 px). ^***^ *P <* 0.001; ^**^ *P <* 0.01; ^*^ *P <* 0.05 (two-sided paired *t*-test).

**Figure S3:**
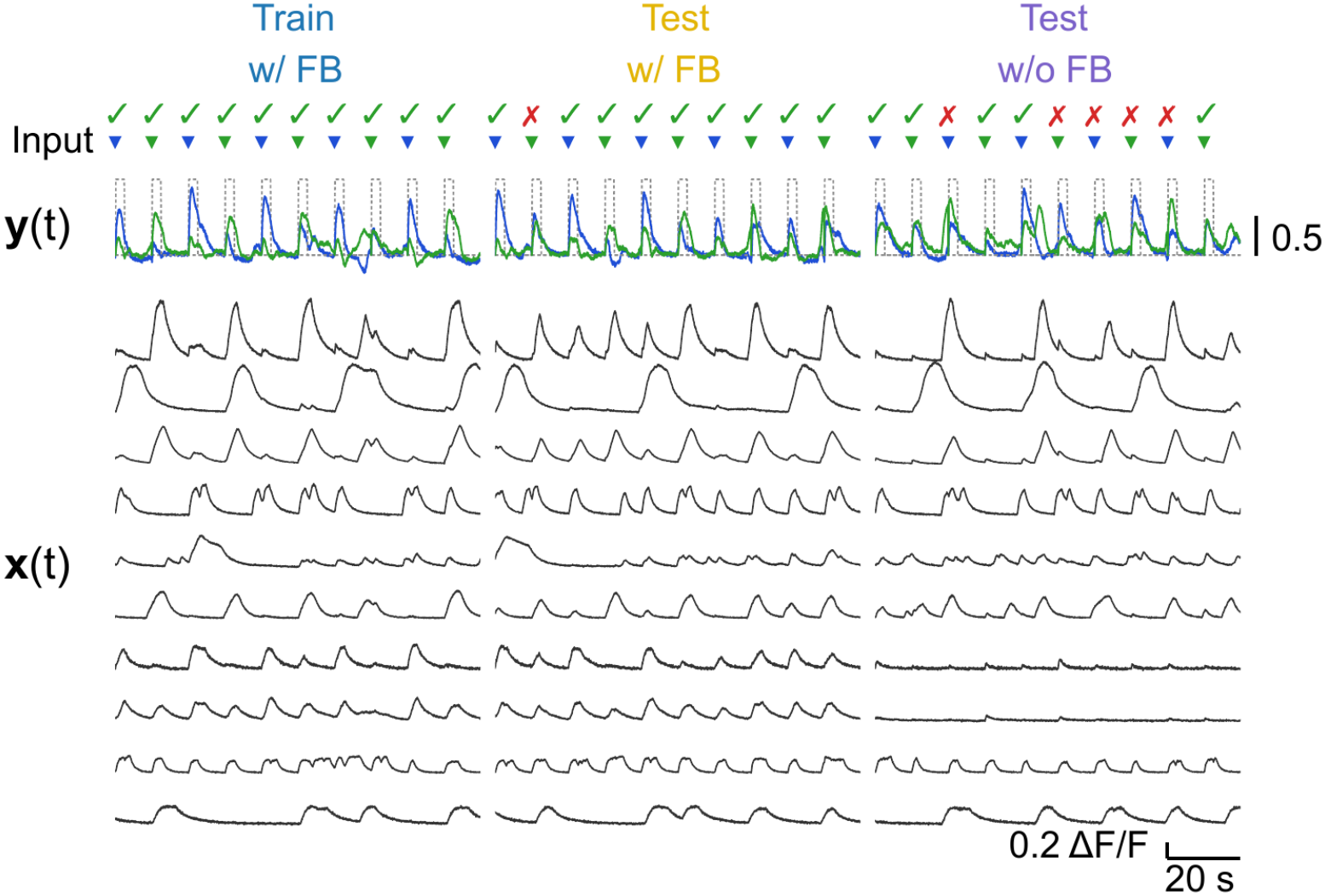
Representative recording of the static image recognition task. Top, digit inputs and readout outputs **y**_0_ (blue) and **y**_4_ (green), with target signals (dashed). Input markers are also colored by the digit presented. Green ticks and red crosses represent correct and incorrect trials, respectively. Bottom, 10 of the 32 reservoir states **x**(*t*). Data are from the same culture as in Fig. 4A.

**Figure S4:**
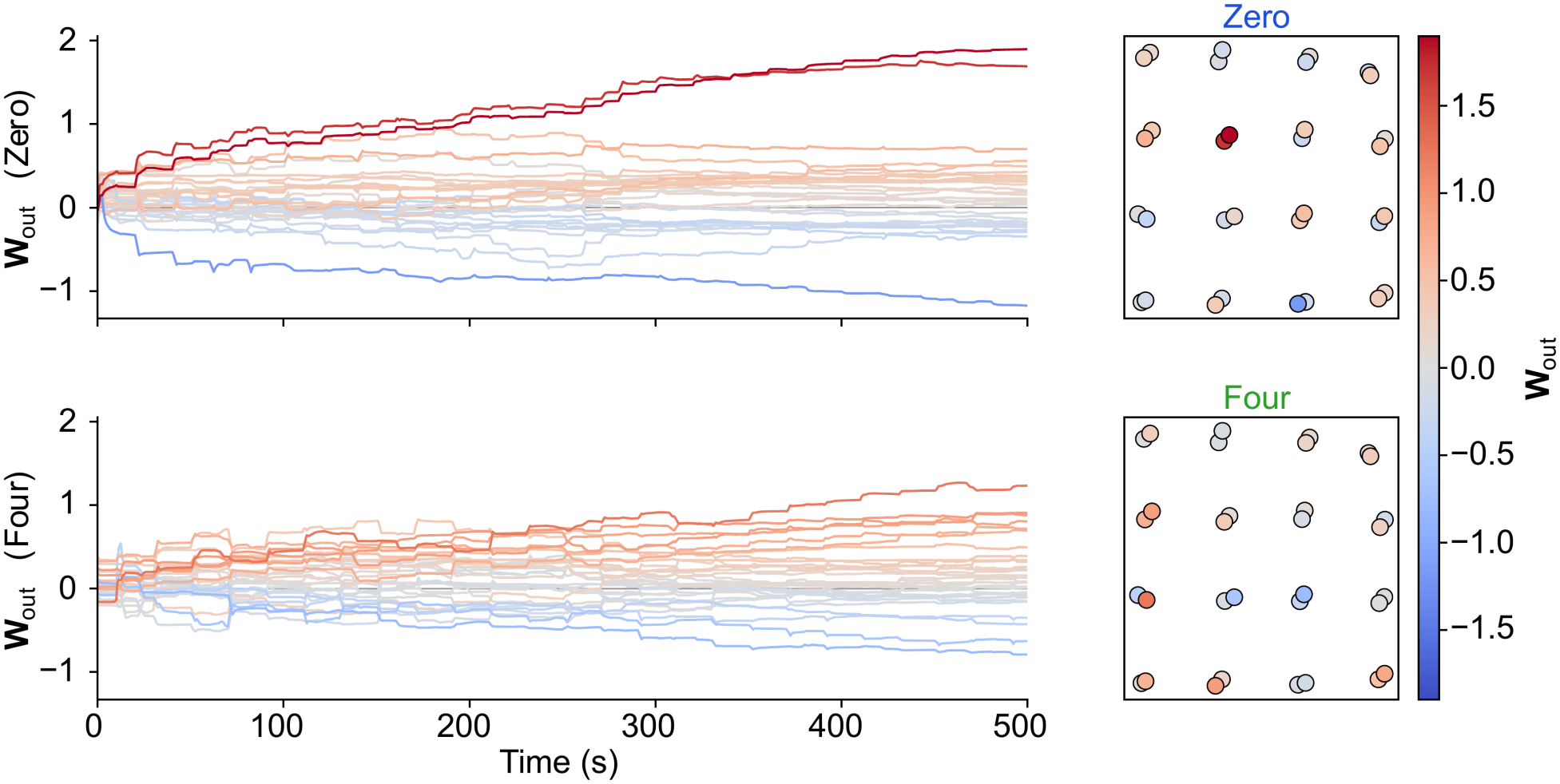
Time evolution and spatial distribution of the readout weights W_out_ during static image recognition. Left, time evolution of readout weights **W**_out_ during training for the output units **y**_0_ (top) and **y**_4_ (bottom). Each line represents the weight from one ROI and is colored according to its final value. Right, spatial distribution of the final **W**_out_ for each output unit. Each circle indicates the center of an ROI. Data are from the same culture as in Fig. 4A.

**Figure S5:**
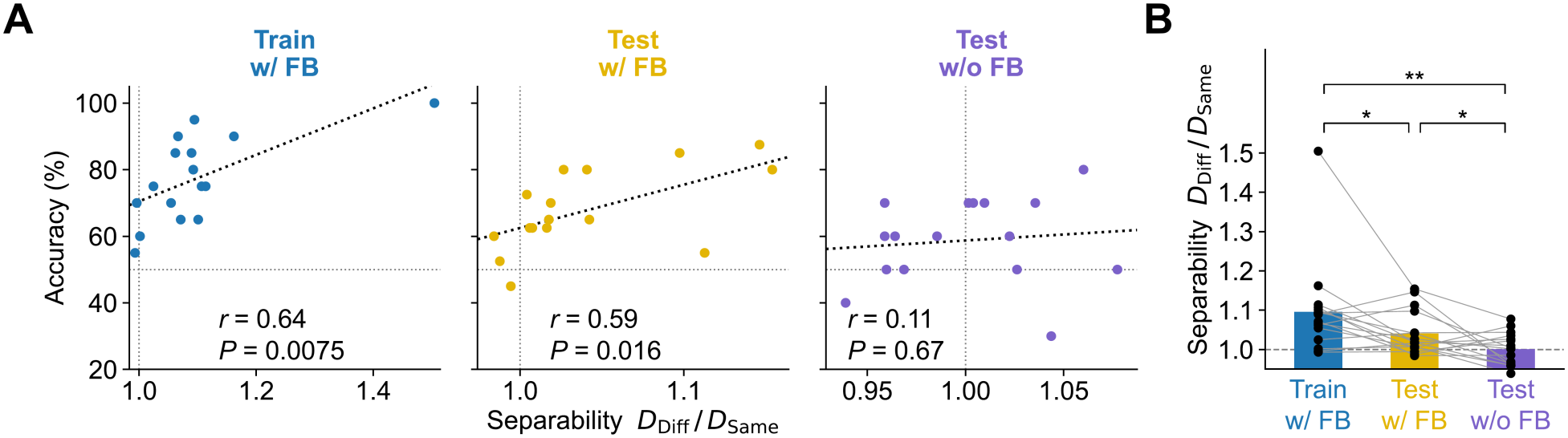
Dependence of classification accuracy on trajectory separability during static image recognition. **(A)** Accuracy as a function of separability *D*_Diff_/*D*_Same_ for training with feedback (Train w/ FB), testing with feedback (Test w/ FB), and testing with the loop opened (Test w/o FB). Each dot represents a single network. The black dotted lines indicate linear regression fits, and gray dotted lines mark the chance level (50%) and *D*_Diff_/*D*_Same_ = 1. *r* and *P* denote the Pearson correlation coefficient and its *P* value, respectively (two-sided Pearson correlation test, *n* = 16). **(B)** Separability in the three conditions. ^*^ *P <* 0.05, ^**^ *P <* 0.01 (two-sided paired *t*-test). Data are from the same culture as in Fig. 4.

**Figure S6:**
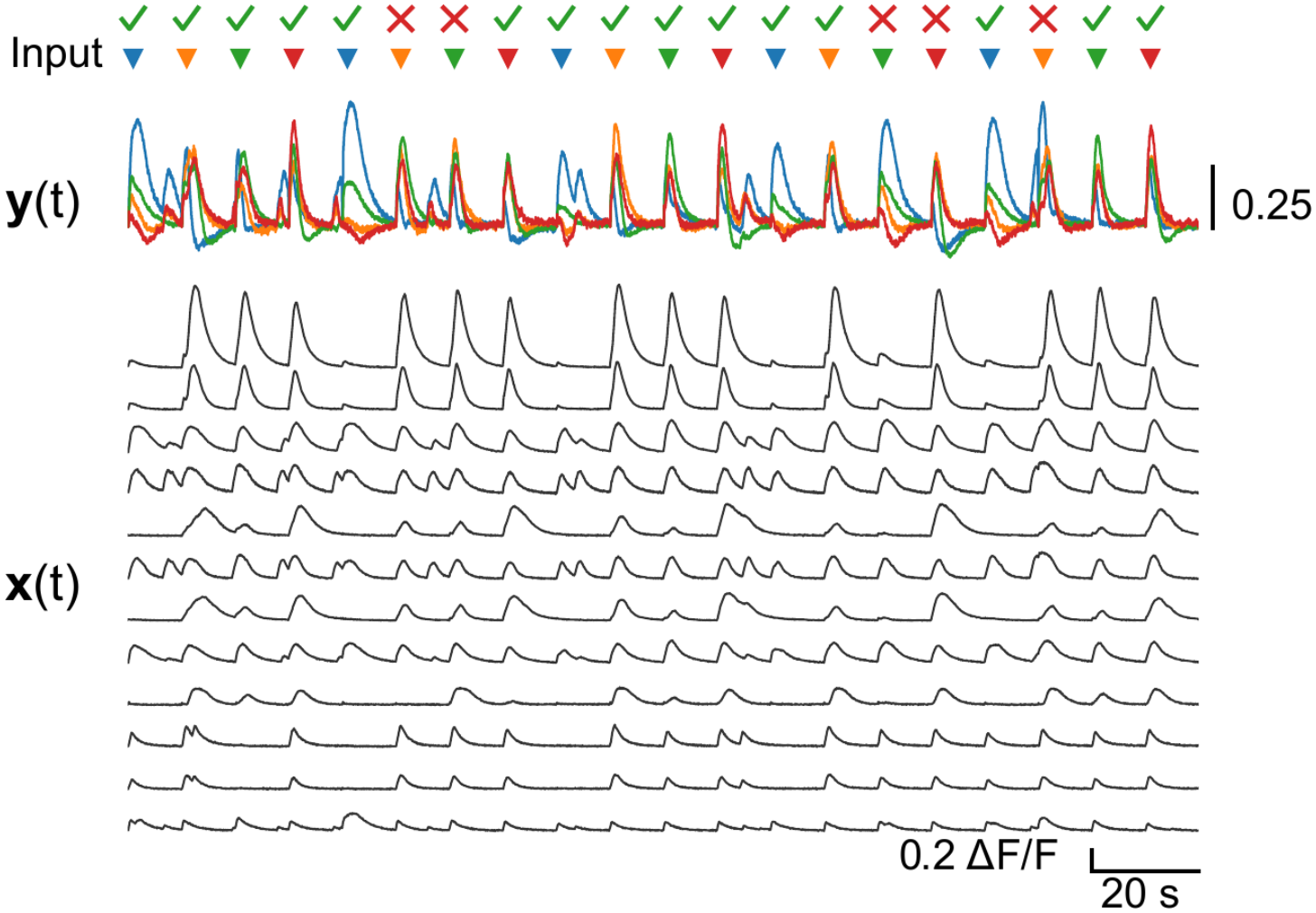
Representative recording of the sequential digit recognition task. Top, outputs **y**_0→0_ (blue), **y**_0→4_ (orange), **y**_4→0_ (green), and **y**_4→4_ (red) in response to sequence inputs. Input markers are also colored by the sequence presented. Green ticks and red crosses represent correct and incorrect trials, respectively. Bottom, 12 of the 32 reservoir states **x**(*t*). Data are from the same culture as in Fig. 5A.

**Figure S7:**
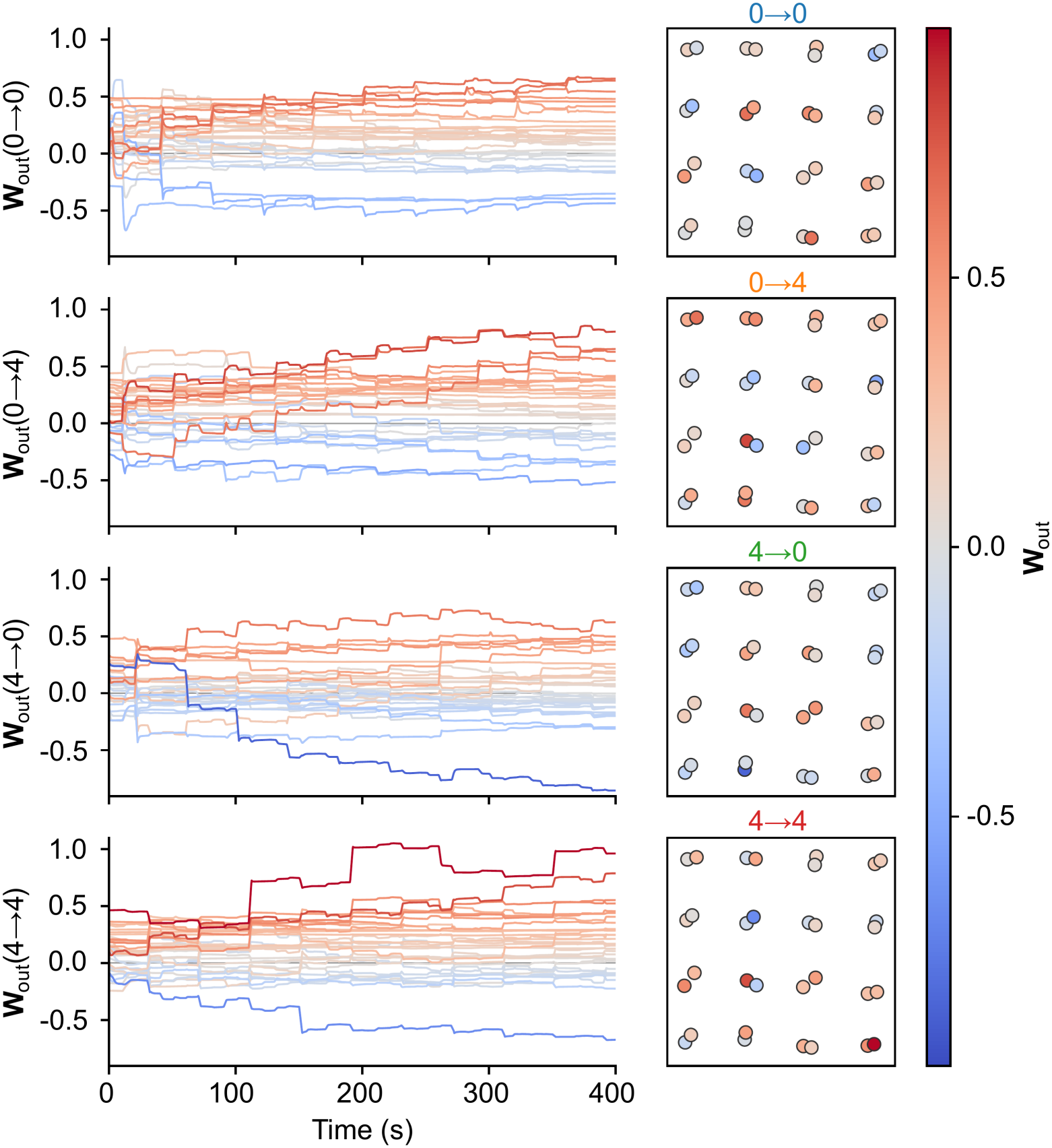
Time evolution and spatial distribution of the readout weights W_out_ during sequential digit recognition. Left, time evolution of **W**_out_ during training for the output units **y**_0→0_, **y**_0→4_, **y**_4→0_, and **y**_4→4_. Each line represents the weight from one ROI and is colored according to its final value. Right, spatial distribution of the final **W**_out_ for each output unit. Each circle indicates the center of an ROI. Data are from the same culture as in Fig. 5A.

**Figure S8:**
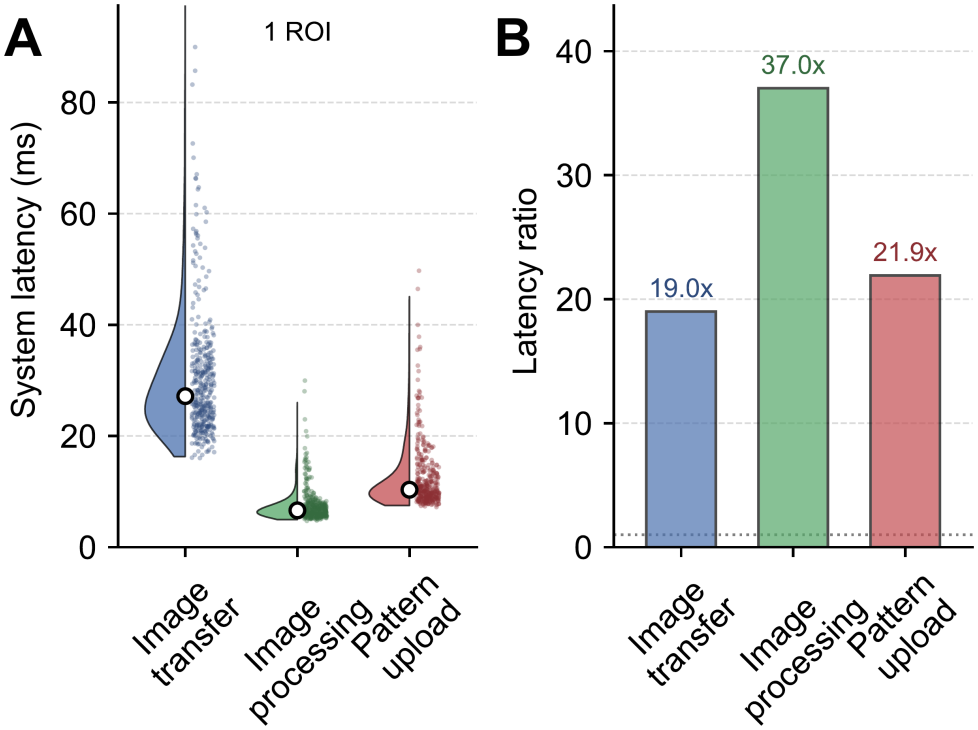
System latency without pixel binning. **(A)** Latency of each operation for a single ROI, measured without pixel binning. White dots indicate the mean, and each dot represents one cycle (*n* = 5000). **(B)** Ratio of the latency without binning to that with 4 × 4 binning, for the same three operations. The dotted line marks a ratio of 1, at which the two are equal. Even with a single ROI, the total latency without binning was approximately 50 ms, exceeding the 40-ms cycle period used in this study.

